# Modeling protein chemical exchange dynamics probed by NMR relaxation dispersion

**DOI:** 10.64898/2026.12.20.775587

**Authors:** Daria Gusew, Kresten Lindorff-Larsen

## Abstract

The structures of conformational states and the transitions between them determine how proteins function. In nuclear magnetic resonance (NMR) spectroscopy, the chemical shift provides information about the structural details of a protein. The fluctuations in chemical shifts due to exchange between conformational states (chemical exchange) can be used to study the dynamics of proteins with NMR experiments. Here, we develop an approach to capture chemical exchange dynamics by mapping the protein dynamics to diffusive motions on a one-dimensional free-energy potential extracted from molecular dynamics simulations. By modelling the fluctuations of the chemical shifts, the model does not impose assumptions about the number and nature of states, instead describing the dynamics as occurring on the free-energy surface. These dynamics are subsequently used to evaluate chemical shift modulations associated with NMR relaxation dispersion rates. We demonstrate our approach using the L99A variant of T4-Lysozyme, thereby directly linking the free-energy surface to experimentally measured NMR relaxation measurements probing millisecond motions in the protein. We further demonstrate how our approach can be used to infer features on the conformational free-energy surface by directly combining the simulation results and experimental measurements. In this way, our approach provides new possibilities for combining simulations and experiments to study protein motions at atomic resolution.

## Introduction

The function of biomolecules, such as proteins, is governed by their structure and dynamics. Protein function often involves transitions between several distinct conformations that can occur on a wide range of timescales. Understanding such motions is thus key to understanding their biochemical properties. Both experimental and computational studies have contributed to our understanding of protein conformational ensembles and motions, either individually or through integrative approaches that combine simulations and experiments. In particular, nuclear magnetic resonance (NMR) spectroscopy probes the dynamics of proteins at different timescales and at atomistic resolution (***Tollinger et al., 2001***; ***Jarymowycz and Stone, 2006***; ***Igumenova et al., 2006***; ***Sapienza and Lee, 2010***). In NMR spectroscopy the chemical shift is a sensitive probe of structure and dynamics. In proteins, it provides detailed information about structural and dynamical features such as secondary structure, intra- and intermolecular interactions, and conformational changes such as protein folding (***Case, 2013***). Kinetic processes on the microsecond-to-millisecond timescale including conformational changes, allosteric transitions and protein folding can be described as chemical exchange or conformational exchange in NMR spectroscopy. Chemical exchange effects in NMR arise from fluctuations in chemical shifts caused by transitions between different conformational states, which lead to modulation of measurable relaxation rates (***Palmer and Koss, 2019***). There are a number of different NMR methods to study chemical exchange in proteins across different timescales. For dynamics in the microsecond-to-millisecond range, Carr–Purcell–Meiboom–Gill (CPMG) and R_1*ρ*_ relaxation dispersion experiments are used with specifically tailored pulse-sequences to characterize conformational exchange processes (***Loria et al., 1999***; ***Mittermaier and Kay, 2006***; ***Hansen et al., 2008***; ***Vallurupalli et al., 2011***; ***Sauerwein and Hansen, 2015***; ***Chiliveri and Deshmukh, 2016***).

In CPMG experiments a relaxation dispersion curve is obtained by measuring the relaxation rate constants of the spins of interest as a function of the interpulse delay time *τ*_CP_. These experiments are usually complex, contain a large number of parameters and are information rich. Chemical exchange can formally be described using the stochastic Liouville equation, which becomes, for a simple two-state exchange process, the Bloch–McConnell equation, and in practice is often used to interpret CPMG experiments by approximating chemical exchange as the reversible interconversion of spins between two distinct conformational states at equilibrium. This model can be a powerful description of chemical exchange, since it is tractable and equations can be solved analytically in specific cases. However, the two-state description is ultimately only a simplification of the underlying complex protein free-energy landscape. As a result, the Bloch–McConnell equations become more difficult, involving possible multiple exchanging states and a more complicated analysis (***Trott and Palmer, 2004***; ***Palmer and Massi, 2006***; ***Koss et al., 2017***). A number of examples exist that cannot be correctly described by only a two-state process, revealing the presence of multiple interconverting states (***Vallurupalli et al., 2019***; ***Tiwari et al., 2026***).

On the computational side, molecular dynamics (MD) simulations have also contributed to the description of structure and dynamics of proteins. MD and NMR have a long history of being used together to describe the structural and dynamical properties of proteins, and advances in computational power have further expanded their capabilities and applications to increasingly slow motions and complex processes (***Levy et al., 1981***; ***Kessler et al., 1988***; ***Palmer and Case, 1992***; ***Chatfield et al., 1998***; ***Peter et al., 2001***). While there is a rich history in using NMR and simulations to study conformational ensembles (***Allison, 2017***; ***Bonomi et al., 2017***), there have been fewer combinations using NMR relaxation measurements that more directly probe protein motions. Examples of the latter include methods that use simulations to interpret NMR relaxation measurements probing fast motions (***Prompers and Brüschweiler, 2002***; ***Maragakis et al., 2008***; ***Salvi et al., 2016, 2019***; ***Kümmerer et al., 2021***; ***Malm et al., 2026***), experiments for improving force fields for simulations (***Aliev et al., 2014***; ***Hoffmann et al., 2020***; ***Kümmerer et al., 2023***) and approaches that combine simulations with chemical exchange measurements to characterize slow motions (***Xue et al., 2012***; ***Lindorff-Larsen et al., 2016***; ***Olsson and Noé, 2017***).

Integrative approaches combine simulations and experiments through a forward model and a statistical framework, such as Bayesian/maximum entropy reweighting of conformational ensembles (***Hummer and Köfinger, 2015***; ***Orioli et al., 2020***; ***Bottaro et al., 2020***; ***Gusew et al., 2026***). These methods have mostly been applied to static data and describe conformational ensembles without explicit timescales. Time-dependent experiments such as NMR relaxation depend on time-correlation functions and therefore require a dynamical description, which can be obtained by reweighting path ensembles (***Brotzakis et al., 2021***; ***Brotzakis and Rekatsinas, 2026***) or by integrating experimental data into Markov state models (***Olsson et al., 2017***; ***Kolloff and Olsson, 2023***). Path reweighting relies on unbiased simulations that sample the transitions, which is often not feasible for slow exchange processes. DynAMMo relaxes this requirement by using dynamic experimental observables to constrain transitions that are absent from the simulation data (***Kolloff and Olsson, 2023***), provided the relevant states are sampled. Alternatively, the sampling limitation can be addressed directly through enhanced-sampling methods, which generally alter the timescales and therefore make it difficult to compare with dynamical experiments (***Gusew et al., 2026***). This can be overcome by describing the dynamics on a low-dimensional free-energy surface obtained from enhanced sampling and reconstructing the timescales by matching the experiments (***Daffern et al., 2022***; ***Henning Hansen et al., 2026***).

Here, we present a framework for modelling and analyzing NMR CPMG relaxation dispersion experiments that captures chemical exchange dynamics of proteins by predicting CPMG relaxation dispersion profiles without imposing assumptions about a specific exchange model. By mapping the protein dynamics to diffusive motions on a free-energy profile (***Daffern et al., 2022***), constructed from an enhanced-sampling simulation (***Wang et al., 2016***) we can describe the dynamics as occurring on the free-energy surface by integration of the Langevin equation. These dynamics are subsequently used to evaluate chemical shift autocorrelation functions associated with NMR relaxation dispersion rates. This model removes assumptions about the number or nature of the states, and makes it possible to reintroduce dynamics into free-energy landscapes from enhanced-sampling simulations by rescaling the Langevin time to the experimental time. With a model for linking computationally generated free-energy landscapes to CPMG experiments, we then show how the two might be directly combined. In particular, we show how one can refine the free-energy landscape by perturbing it and comparing the resulting relaxation rates against the unperturbed baseline values and experimental data. We demonstrate our approach on the well-studied L99A mutant of T4-lysozyme, where the predicted CPMG relaxation dispersion profiles agree with experiment for specific residues known to undergo chemical exchange. This exchange arises primarily from the rotation of the phenylalanine 114 side chain, together with smaller residue-specific structural rearrangements. This provides a route from free-energy landscapes obtained by enhanced sampling to the timescales probed by relaxation dispersion experiments.

## Theory

### Langevin dynamics

To model the chemical exchange dynamics, we describe the state of one single nuclear spin by a state coordinate *q* as a function of time *t*. Changes in the chemical environment (e.g. chemical exchange) of the system associated with conformational changes will be reflected in changes in the variable *q*(*t*). The chemical exchange dynamics are described by diffusive motions on a one-dimensional free-energy potential following Langevin dynamics according to:

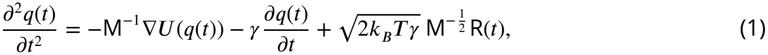

where M is the mass, *U* is the potential of mean force, *γ* is equal to the collision rate and R(*t*) is a stationary Gaussian process with zero mean ⟨R(*t*)⟩ = 0 and ⟨R(*t*), R(*t*^′^)⟩ = *δ*(*t* − *t*^′^) (***Leimkuhler and Matthews, 2013***; ***Fass et al., 2018***; ***Kieninger and Keller, 2022***).

### Chemical shift autocorrelation

The chemical shift, *δ*, of a nucleus depends on its chemical environment and can be measured for NMR-active nuclei such as ^15^N, ^13^C and ^1^H. In practice the shifts can be predicted from a protein structure using methods such as SHIFTX2, SPARTA+, PPM and others (***Shen and Bax, 2010***; ***Han et al., 2011***; ***Li and Brüschweiler, 2012***; ***Darrows et al., 2025***). Given the trajectory *q*(*t*) capturing the conformational and chemical state of the system, a mapping of *q*(*t*) → *δ*(*q*(*t*)) gives the corresponding time-dependent chemical shift trajectory. The temporal correlation of the resulting chemical shift fluctuations is described by the chemical shift autocorrelation function *g*(*τ*) and takes on the form:

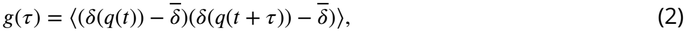

where 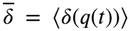 is the mean chemical shift, *τ* is the time interval between observations and the angular brackets denote ensemble averaging. *g*(*τ*) characterizes how rapidly chemical shift fluctuations lose their temporal correlation as a result of the exchange dynamics. This correlation function can subsequently be used to approximate the chemical exchange contribution observed in NMR CPMG relaxation dispersion experiments (***Deverell et al., 1970***; ***Xue et al., 2012***).

### Exchange induced spin relaxation rate 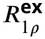 CPMG

The transverse relaxation rate *R*_2_ is a sum of several different physical contributions such as dipole-dipole interactions, chemical shift anisotropy, scalar relaxation, chemical exchange and other effects. In the following, we consider only the contribution arising from chemical exchange. In the fast exchange limit, the exchange-induced spin relaxation rate can be expressed in terms of the chemical shift autocorrelation function *g*(*τ*) (***Abragam, 1961***):

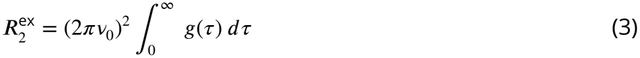

with *ν*_0_ being the Larmor frequency for a specific spin and magnetic field. This theory can be extended for the spin lock experiment (***Deverell et al., 1970***):

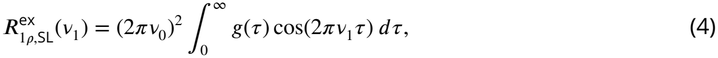

where *ν*_1_ is the spin lock frequency. The same can be done for the Carr-Purcell-Meiboom-Gill (CPMG) experiments (***Xue et al., 2012***)

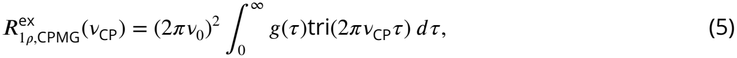

where tri(x) is a triangle-wave function consisting of the linear segments connecting the points (x,y) = (0,1), (*π*,-1), (2*π*,1) and so on, with the frequency *ν*_CP_ being defined as *ν*_CP_ = 1/4*τ*_CP_ (***Abragam, 1961***; ***Xue et al., 2012***). If the chemical shift autocorrelation function *g*(*τ*) is expressed as a sum of *N* exponential functions

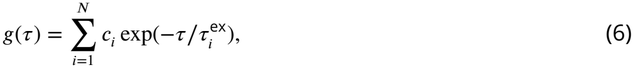

Eq. (3), (4) and (5) can be derived in the analytical form

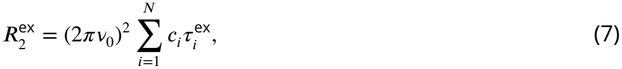

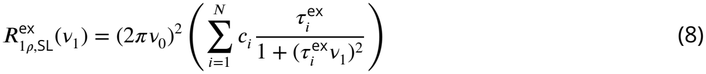

and

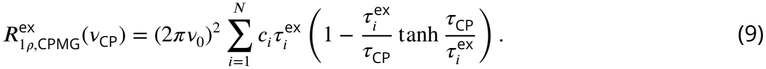

The timescales *τ*^ex^ and amplitudes *c* allow for the direct analytical calculation of the corresponding relaxation dispersion profiles (***Abragam, 1961***; ***Deverell et al., 1970***; ***Xue et al., 2012***).

### Prediction of chemical exchange via NMR CPMG relaxation dispersion profiles

Building on the theoretical framework described above, we consider in the following chemical exchange without imposing assumptions about the number or nature of the underlying states. Instead of representing the system as a set of predefined conformational states, we describe the exchange dynamics directly in terms of the free-energy landscape of the protein. This provides an alternative framework in which intermediate states and exchange dynamics can be described from the energy landscape rather than being specified beforehand.

The workflow of the approach leads from the conformational ensemble to the predicted CPMG relaxation dispersion rates and a comparison with experimental data (Fig. 1). First, we sample the system’s conformational dynamics. Because we model exchange dynamics via a free-energy surface, this can be done either by direct MD simulations or by enhanced-sampling methods such as metadynamics (***Barducci et al., 2008***; ***Bussi and Laio, 2020***). From these simulations, we construct a one-dimensional free-energy potential as a function of the state coordinate *q*, which for example can be along the reaction coordinate (RC) used during sampling. This workflow can in general be combined with any methodology capable of providing a sufficiently resolved free-energy landscape of the protein, which makes this framework applicable across a broad range of computational methods.

**Figure 1.**
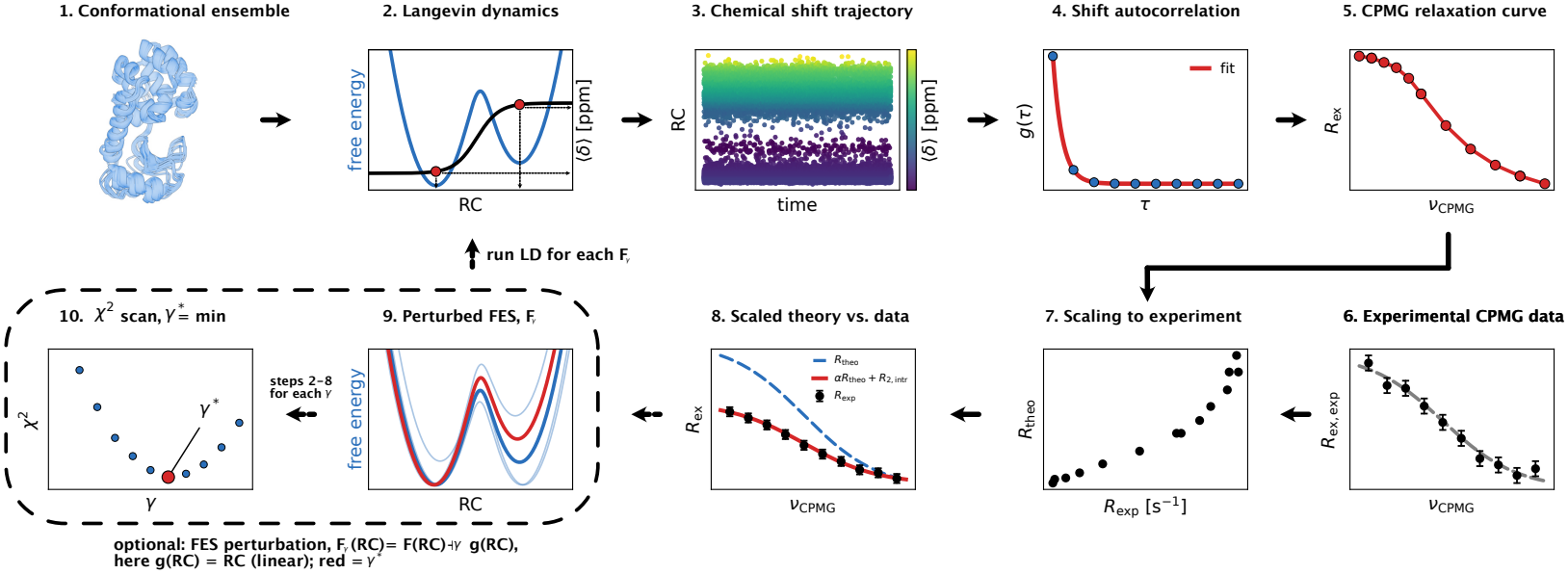
Schematic of the workflow. **(1)** A conformational ensemble of the protein is sampled with enhanced-sampling MD simulations. **(2)** A one-dimensional free-energy potential is constructed along a reaction coordinate (RC) and Langevin dynamics are simulated on it. **(3)** A chemical shift profile is established connecting the average chemical shift changes over the reaction coordinate to the free-energy potential. Mapping the Langevin trajectory onto this profile results in a chemical shift trajectory that describes the chemical exchange dynamics. **(4)** The autocorrelation function of the chemical shift trajectory is computed and fitted with a sum of exponential functions. **(5)** The fit parameters yield the NMR CPMG relaxation dispersion profile. **(6)** The theoretical profile is compared with the experimental CPMG relaxation dispersion data. **(7)** The theoretical rates are linearly scaled to the experimental rates, giving a scaling factor *α* and an intrinsic relaxation offset *R*_2,intr_. **(8)** The scaled theoretical profile is compared with the experimental data. The free-energy potential can optionally be perturbed (dashed). **(9)** The free-energy potential is perturbed as *F*_*γ*_ (RC) = *F* (RC) + *γ g*(RC) (shown here for a linear *g*), and steps 2–8 are repeated for each *γ* of a grid. **(10)** The agreement with the experiment is quantified by *χ*^2^(*γ*), and the *γ*^*^ with the lowest *χ*^2^ (red) defines the final refined free-energy potential.

Once we have generated a free-energy landscape, we can now perform fast simulations by modelling dynamics as diffusive motions on the free-energy potential using Langevin dynamics (Eq. (1)). To model the chemical exchange dynamics, we calculate how the chemical shift changes over time according to the protein’s conformational states. To do so, we also calculate, for each nucleus of interest, a chemical shift profile to determine how the chemical shift changes as a function of the reaction coordinate, essentially connecting the observed chemical shift variations to the free-energy potential.

The chemical shift can then be mapped onto the time evolution of the reaction coordinate obtained from the previously sampled Langevin dynamics, yielding time-dependent chemical shift modulations that encode the chemical exchange dynamics of the system. To simulate the CPMG relaxation dispersion profiles 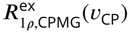 we first compute the chemical shift autocorrelation functions according to Eq. (2). As a convenient way of Fourier transforming these, we then fit them with a sum of exponential functions, providing the relevant timescales and amplitudes. The resulting fit parameters are used to predict the NMR relaxation dispersion rates via Eq. (9).

To compare with experimental data, we then rescale the predicted CPMG relaxation rates using the experimental data, which recovers the timescales that are lost in the enhanced-sampling simulation. The agreement between the rescaled predicted and the experimental CPMG relaxation dispersion curves is quantified by the *χ*^2^ value.

Optionally, the low-dimensional free-energy surface can be refined against the experimental data to improve agreement. For this, the free-energy surface is modified with a range of perturbations, and the whole workflow is repeated for each perturbed potential and the resulting *χ*^2^ values are scanned. The perturbation with the lowest *χ*^2^ defines the experimentally refined free-energy surface.

## Results and Discussion

### Modeling chemical exchange induced relaxation dispersion in T4-Lysozyme

To demonstrate our method, we studied the L99A variant of lysozyme from the T4 bacteriophage (L99A T4L). L99A T4L is a well-characterized model system that has been extensively studied to investigate protein conformational dynamics, including through numerous studies of chemical exchange dynamics (***Baase et al., 2010***; ***Bouvignies et al., 2011***; ***Wang et al., 2016***; ***Vallurupalli et al., 2016***; ***Xue et al., 2019***; ***Sanabria et al., 2020***; ***Tiwari et al., 2026***). L99A T4L has a large internal cavity in the C-terminal domain of the protein and was found to interconvert between two folded states on the millisecond timescale. These two states have distinct structures (Fig. 2) that are overall similar, but show differences mainly within the internal cavity. In the major ground (G) state the side chain of phenylalanine 114 (Phe114) is exposed to the solvent, while the minor or ‘excited’ (E) state is associated primarily with a rotation of the side chain towards the protein core, a change in helical structure, along with smaller residue-specific structural rearrangements in the cavity. NMR relaxation dispersion experiments have shown that this state is sparsely populated at ~ 3%. We used a previously published metadynamics simulation of L99A T4L to construct the free-energy potential along the path collective variable S_path_ (see Methods and ***Wang et al. (2016***)). S_path_ represents the progress along a transition pathway that is based on the root-mean-square-deviation (RMSD) between the current structure and a set of reference structures along the pathway between the G and E states.

**Figure 2.**
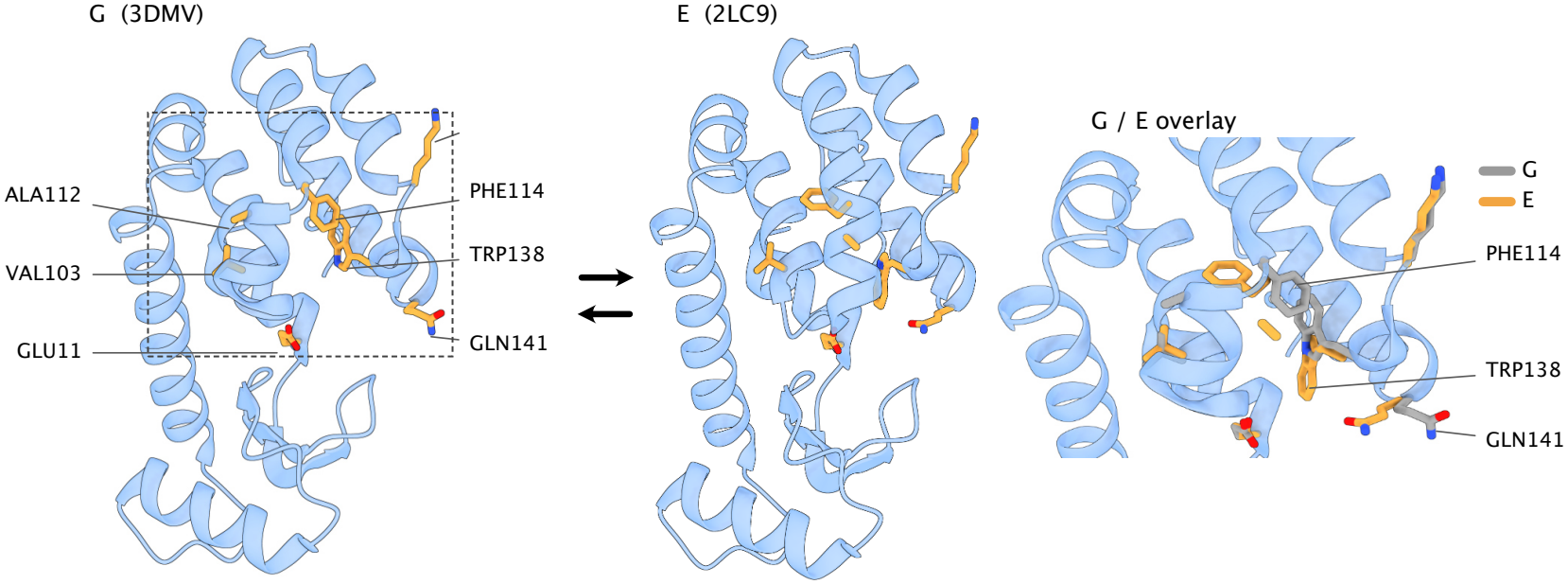
Structures of the major G state (PDB ID 3DMV) and the minor E state (PDB ID 2LC9) of the L99A cavity mutant of T4-Lysozyme (T4L). The two structures are overall similar, except for the region around the internal cavity (dashed box), where distinct conformational changes occur. The right panel shows an overlay of this region in the G (grey) and E (orange) states. Residues discussed in the text are shown and labeled (Glu11, Val103, Ala112, Phe114, Trp138 and Gln141). The largest change is the rotation of the Phe114 side chain along with smaller changes for the surrounding residues.

When projecting the free-energy surface on S_path_ we can see a deeper basin around S_path_ = 6 corresponding to the G state and a broader basin around S_path_ = 20 corresponding to the E state, which are separated by an energy barrier around S_path_ = 13 (***Wang et al., 2016***). Subsequently, we performed Langevin dynamics simulations on the extracted free-energy potential along S_path_ (Fig. 3(A)), recovering the free-energy profile with small differences at the highest free energies (Fig. 3(B)).

**Figure 3.**
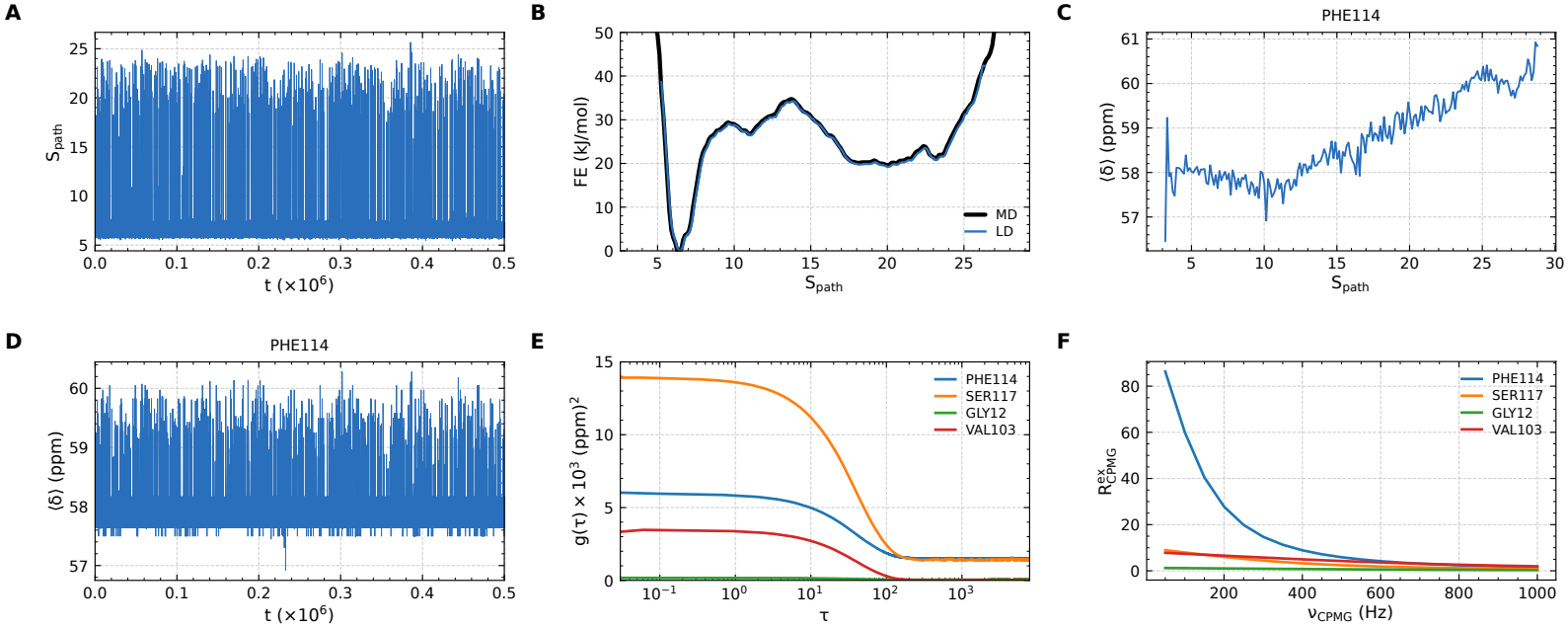
**(A)** Langevin dynamics simulation of the coordinate S_path_ on the constructed free-energy potential from the metadynamics simulations. **(B)** Projected free-energy surface from the Langevin simulations (blue) overlaid on the reference potential (black) from the metadynamics simulation (***Wang et al., 2016***) along the reference path coordinate S_path_. **(C)** Chemical shift profile for the spin nuclei ^13^C^*α*^ of Phe114 describing the average chemical shift as a function of S_path_. **(D)** Chemical shift trajectory resulting from the mapped chemical shift profile of Phe114 to the Langevin dynamics simulations. **(E)** Representative chemical shift autocorrelation functions, *g*(*τ*), for the calculated ^13^C^*α*^ chemical shifts (using ShiftX2). The residues shown represent examples with different timescales and amplitudes of the chemical-shift modulations. Gly12 is shown as a representative for a residue with little exchange. **(F)** NMR CPMG relaxation dispersion profiles for the representative residues Gly12, Val103, Phe114, Ser117 are shown.

Next, we calculated the chemical shift for each relevant nucleus (backbone ^13^C^*α*^ and ^13^C^′^) in each structure to determine chemical shift profiles, which describe how the average chemical shift changes as a function of S_path_. Here, we focus on ^13^C nuclei, because their chemical shifts are predicted more accurately by existing chemical shift forward models than those of other nuclei (***Han et al., 2011***). As an example we show the profile for how the average ^13^C^*α*^ chemical shift of Phe114 changes along the reaction coordinate upon transition from the G to the E state representing the rotation of the side chain during the conformational change (Fig. 3(C)).

Subsequently, we mapped the averaged chemical shift along S_path_ onto the time evolution of S_path_(*t*) to calculate the chemical dynamics that encode the conformational dynamics of the protein (Fig. 3(D) for ^13^C^*α*^ Phe114). The traces characterize the chemical exchange dynamics and are related to the NMR CPMG relaxation dispersion rates 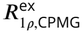 via Eq. (9). To obtain relaxation dispersion profiles, we calculated the autocorrelation functions *g*(*τ*) for each residue in L99A T4L and used them to calculate the 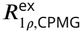 profiles (see Methods).

Calculations of the autocorrelation functions (Fig. 3(E)) and the corresponding calculated ^13^C^*α*^ CPMG relaxation dispersion profiles (Fig. 3(F)) demonstrate that the residues undergo different conformational exchange, as reflected by their distinct decay times and amplitudes. Representative examples include Gly12, Val103, Phe114 and Ser117 showing different dynamic behaviors. Gly12 is an exemplary residue that does not show conformational exchange, whereas the others display distinct exchange time scales and amplitudes.

Thus, by combining enhanced-sampling simulations, chemical shift calculations, and one-dimensional Langevin simulations our approach can be used to capture residue-specific differences in conformational dynamics and predict the corresponding relaxation dispersion profiles for the chemical exchange dynamics.

### Recovering timescales

The CPMG relaxation dispersion profiles calculated above are based on an enhanced-sampling simulation and a low-dimensional description of the protein motions, so that the resulting motions are not described on a physical timescale. As a result, the absolute magnitudes of the predicted profiles are not reproduced. The model does capture the relative contributions of the chemical exchange for the different residues, as for example Phe114 shows the slowest decay. To compare the predicted rates with experimental data, we therefore rescale them using the experimental profiles.

For the rescaling, we used the experimental CPMG relaxation dispersion curves of the backbone ^13^C^*α*^ and ^13^C^′^ nuclei of the L99A cavity mutant of T4L, which has previously been fitted to a two-state exchange model (***Bouvignies et al., 2011***). We first identified the residues with the most significant chemical exchange (see Methods and Fig. S1): Glu11, Val103, Ala112, Phe114, Lys135, Trp138 and Gln141 (Fig. 2). We then compared their experimental rates with those predicted by our model, using a linear rescaling (see Methods) with two fitting parameters. The global scaling factor *α* adjusts the amplitude of the predicted exchange contribution and the residue and nucleus specific *R*_2,intrinsic_ accounts for relaxation in the absence of exchange.

Here, we rescaled the computed relaxation rates to the experimental data using the ^13^C^*α*^ and ^13^C^′^ data jointly, which fixes one global scaling factor for both nuclei. For comparison, we also rescaled using each nucleus separately (^13^C^*α*^ in Fig. S2 and ^13^C^′^ in Fig. S3). The approach is thus applicable to a single type of nucleus as well as to several nuclei jointly.

Fig. 4(A) shows the jointly rescaled CPMG relaxation rates for ^13^C^*α*^ together with the experimental data and the fitted two-state exchange model (the corresponding ^13^C^′^ curves are shown in Fig. S4). For some residues, such as Glu11 and Lys135, the rescaled profiles agree well with the experiment, which is reflected in their comparably low 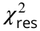 values. However, for the majority of the residues, there is a discrepancy between the predicted and experimental relaxation rates. For ^13^C^′^, only Trp138 is described well 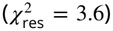, while the other residues deviate from the experimental data.

**Figure 4.**
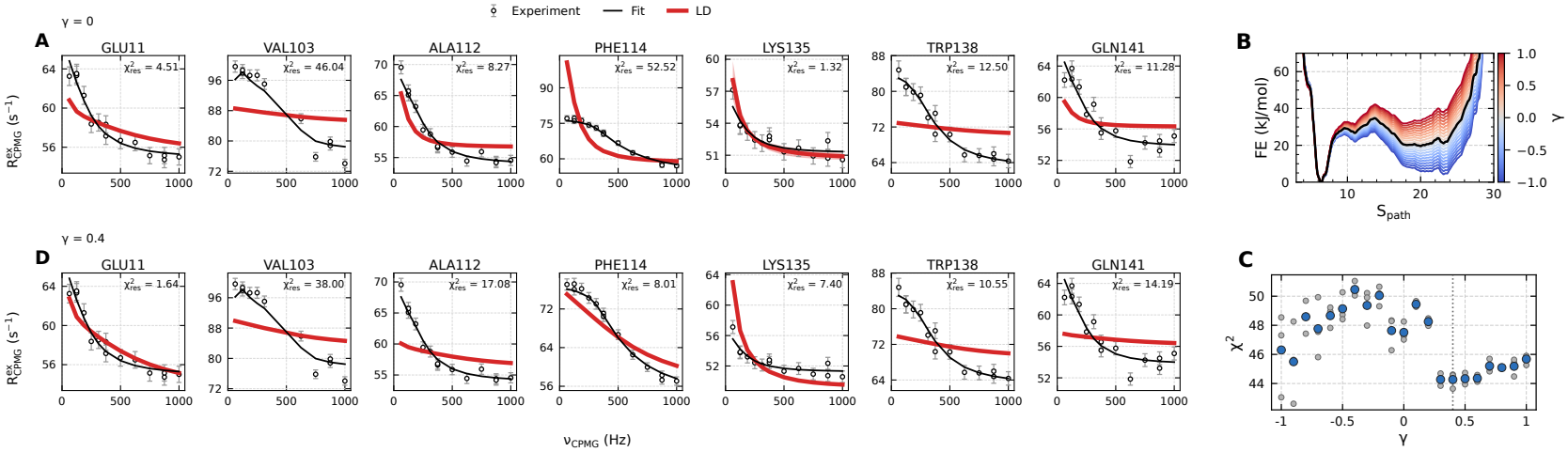
Predicted and rescaled ^13^C^*α*^ 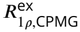 relaxation dispersion profiles, with joint rescaling to ^13^C^*α*^ and ^13^C^′^ data. (A) ^13^C^*α*^ profiles for Glu11, Val103, Ala112, Phe114, Lys135, Trp138 and Gln141 from the Langevin dynamics (LD, red) for the unperturbed free-energy surface (*γ* = 0), overlaid with experimental data from (*Bouvignies et al*., *2011*) and the corresponding fitted two-state exchange model (black). The theoretical rates are rescaled to the ^13^C^*α*^ and ^13^C^′^ data together. The 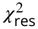 of each residue is given in the panel. (B) Perturbed free-energy surfaces with varying *γ* slopes, where *γ* ranges from −1 to 1 in increments of 0.1. The unperturbed surface (*γ* = 0) is shown in black. (C) Global *χ*^2^ as a function of the *γ* perturbation. The mean over three replicas is shown in blue and the individual replicas in gray. The dotted line marks *γ* = 0.4. (D) Same as (A) for *γ* = 0.4.

This approach provides a way to reintroduce the timescales of conformational dynamics that are otherwise lost in enhanced-sampling simulations, allowing a direct comparison with experimental measurements.

### Free energy refinement

In the previous section, we compared the predicted relaxation dispersion profiles with the experimental data, which showed disagreement for several residues exhibiting chemical exchange. Since the conformational dynamics are inherently connected to the free-energy landscape, these discrepancies suggest that the one-dimensional free-energy potential from the enhanced-sampling simulations may not fully capture the complexity of the protein’s conformational dynamics. This suggests that our initial assumption that the MD simulation provides a sufficiently accurate representation of the protein dynamics was not fully correct and that the observed disagreement with the experimental data may arise from an incomplete or imperfectly sampled conformational ensemble.

To address these discrepancies, we implemented a data-driven refinement approach in which the free-energy potential from the MD simulation is adjusted using the experimental CPMG relaxation dispersion data. Such approaches are capable of refining molecular simulations by incorporating time-dependent experimental observables into the model (***Gusew et al., 2026***).

Here, the experimental relaxation dispersion data is used to determine small corrections to the original free-energy potential, with the aim of improving the agreement between the relaxation rates predicted from our approach and those measured experimentally. The resulting perturbed free-energy potential therefore provides an experimentally refined representation of the conformational landscape that can be assessed based on its ability to reproduce the observed relaxation dispersion rates.

To do so, we defined a number of perturbed free-energy profiles with varying G and E state populations (Fig. 4(B)). Specifically, we modified the original free-energy surface by introducing a linear correction with a slope *γ* (see Methods), shifting the relative populations of the two states (Fig. S5(A)). Here, *γ* = 0 corresponds to the baseline prior, which is our original free-energy potential from the MD simulation that we refine against experimental CPMG data.

We repeated the calculations of the CPMG data for each perturbed free-energy profile and compared the resulting relaxation rates with the experimental data. The global *χ*^2^ over all *γ* perturbations (Fig. 4(C)) is lowest for *γ* = 0.3–0.6 with *γ* = 0.4 giving the best agreement with the experimental data. The predicted and experimental curves at *γ* = 0.4 (Fig. 4(D)) show better agreement for several residues, most strongly for Phe114 (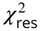 from 52.5 to 8.0) and also for Val103 and Glu11, while Ala112, Lys135 and Gln141 become worse for ^13^C^*α*^. For ^13^C^′^ the residue-specific 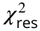 decreases for most residues, except for Trp138 and Ala112, which become worse. The residue-specific 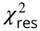 as a function of *γ* is shown for the joint fit of ^13^C^*α*^ and ^13^C^′^, together with the contributions of the ^13^C^*α*^ and ^13^C^′^ data to this joint fit (Fig. S6). No single value of *γ* leads to an improved description of all residues, and each residue behaves slightly differently. ^13^C^*α*^ of Phe114 improves most strongly, with a clear drop at 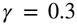, which is also visible in the joint 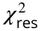. The ^13^C^′^ data of Glu11, Val103, Gln141 and Lys135 improve slightly around *γ* = 0.3 and 0.4, whereas ^13^C^′^ of Trp138 gets worse. For ^13^C^*α*^, Ala112 and Lys135 get worse at positive *γ*. Relative to the experimental errors, the ^13^C^*α*^ curves are generally described better than the ^13^C^′^ curves. Phe114 contributes most strongly to the reduction of the global *χ*^2^ (Fig. S6) and is the primary driver of the optimal perturbation. This agrees with previous findings that the chemical exchange dynamics arise primarily from the rotation of the Phe114 side chain, along with smaller residue-specific structural rearrangements in L99A T4L.

At *γ* = 0.4, the free energy of the E state is raised relative to the G state, which increases Δ*G* from 3.5 kcal mol^−1^ at *γ* = 0 to 4.8 kcal mol^−1^ (Fig. S5(B)). Both values differ from the 2.1 kcal mol^−1^ obtained from the two-state analysis of a larger set of NMR relaxation dispersion experiments. The fitted global scaling factor *α* increases from about 0.5 to about 0.9 between *γ* = 0.2 and *γ* = 0.3 (Fig. S7(A)). The fitted *R*_2,intrinsic_ values are mainly independent of *γ* (Fig. S7(B,C)), except for Phe114 (^13^C^*α*^) and to a smaller extent, Trp138 (^13^C^′^). The global scaling factor *α* and the residue-specific *R*_2,intrinsic_ are partly correlated, because a change in the amplitude of the predicted dispersion can be compensated by a shift of the offset. This is most pronounced for residues whose dispersion curves do not reach a plateau within the measured range of *ν*_CPMG_, such as Phe114 (^13^C^*α*^). To test whether this scaling transfers between nuclei, we also applied the time-scaling factor *α* obtained for one nucleus to the other. For *γ* ≳ 0.1 the two nuclei yield similar *α* (Fig. S8A) and the borrowed value describes the data similarly to the nucleus’s own (Fig. S8B,C). For *γ* ≤ 0 the *α* values differ and the transfer is more difficult in particular from ^13^C^′^ to ^13^C^*α*^.

When looking at the chemical shift profiles along S_path_ (Fig. S9) and the chemical shifts per MD frame along S_path_ (Fig. S10) a pronounced shift change of approximately 2 ppm is seen for ^13^C^*α*^ Phe114 and Val103, whereas Ala112 shows a change of approximately 1 ppm. The remaining residues mainly fluctuate around relatively constant values across the sampled region. ^13^C^′^ chemical shifts only show a substantial change for Val103 and smaller changes for the rest. This may explain why Phe114 dominates the *γ* dependence of the overall *χ*^2^ since it is the only residue whose calculated shift change is both large and reproduced by the experimental dispersion. Val103 also has a pronounced shift difference, but the predicted dispersion does not match its experimental profile and tilting the FES does not improve the agreement.

Overall, tilting the free energy improves the agreement for residues whose chemical shift change along S_path_ is large enough. However, a single perturbation of the free energy cannot improve all residues simultaneously. Our results therefore show that the approach, which links a simulated free-energy landscape and Langevin dynamics to measured CPMG relaxation dispersion can be applied to several nuclei and captures part of the experimental exchange.

## Conclusion

Here, we have presented a model for describing protein chemical exchange dynamics as probed by NMR relaxation dispersion experiments. In our approach, we used an enhanced-sampling MD simulation to construct a one-dimensional free-energy potential on which the protein’s dynamics are modeled as diffusive motions via Langevin dynamics. These trajectories are subsequently used to predict chemical shift autocorrelation functions from which NMR CPMG relaxation dispersion profiles are calculated. We demonstrated the approach using the well-characterized L99A mutant of T4-lysozyme and compared the predicted relaxation rates with experimental data. To improve the agreement between predicted and experimental relaxation rates, we further employed a free energy refinement approach in which the initial free-energy potential was systematically modified based on the discrepancy between the predicted and experimental relaxation rates.

The model showed limitations in the agreement with the experimental data, with clear discrepancies between the predicted and experimental relaxation rates for most residues. Tilting the free-energy landscape improved the agreement, which suggests that the original landscape does not fully capture the conformational dynamics of the protein. While several residues improved, the overall improvement in agreement with experiments was mainly driven by Phe114.

A key limitation is that an imperfect free-energy landscape cannot capture the required dynamics. Here, this applies to the metadynamics simulation, and the landscape is at best only as good as the reaction coordinate and force field used to construct it. Furthermore, the accuracy of the predicted chemical shifts limits what can be resolved. Chemical shift predictors have errors of roughly 0.5–1 ppm for ^13^C shifts and 2–3 ppm for ^15^N (***Shen and Bax, 2010***; ***Han et al., 2011***). Shift changes between the states of this size or smaller, as for most residues here (about 1 ppm), cannot be distinguished reliably from the prediction error. Only residues with larger changes, such as Phe114 with about 2 ppm, give a predicted exchange contribution.

While this method has several limitations, including inaccuracies in the force field and the chemical shift predictor, potential sampling problems and the use of imperfect reaction coordinates, it also offers several advantages over previously described methods. By modelling the conformational dynamics as diffusive motions described by Langevin dynamics on the reconstructed free-energy potential, our approach does not require a priori assumptions about the number or nature of exchanging states. This shifts the framework beyond conventional discrete two or three-state models and allows for a more general description of chemical exchange. Such a model, which is independent of assumptions about the number and nature of the exchanging states, could potentially help guide NMR experiments and provide insights into the presence of otherwise uncharacterized intermediate states.

Furthermore, because the free-energy potential is constructed from a metadynamics simulation, the physical timescales of the underlying dynamics are distorted. Our approach addresses this limitation by rescaling the predicted relaxation rates against experimental data, thereby recovering the relevant timescale information. This information would otherwise be inaccessible from standard enhanced-sampling MD simulations, where the acceleration of the dynamics prevents a direct interpretation of the simulated timescales. One limitation in the current approach is that we assume a constant diffusion coefficient across the free-energy profile. It is possible to estimate a position-dependent diffusion coefficient from simulations (***Hummer, 2005***), which could also be used as input. Alternatively, since it is possible to transform a free-energy profile into one with a constant diffusion coefficient (***Krivov and Karplus, 2008***), it should in principle be possible to correct for this using a more elaborate refinement of the free-energy profile against experiments.

Other possible improvements could include modelling dynamics using additional degrees of freedom. Since the original metadynamics simulation was performed using two reaction coordinates (S_path_ and an orthogonal Z_path_; ***Wang et al. (2016***)), an alternative approach would be to construct a two-dimensional free-energy surface projecting the simulation onto both coordinates. Langevin dynamics simulations could then be performed directly on this two-dimensional landscape, providing a more complete representation of the underlying conformational dynamics. This could potentially capture dynamical features that are lost upon projection onto only a single coordinate and may reduce or eliminate the need for iterative refinement of the free-energy potential to achieve better agreement with the experimental data. Future work could also replace the metadynamics free-energy landscape with one derived from ensembles generated by deep-learning models such as BioEmu (***Lewis et al., 2025***), provided that they reproduce the populations of the G and E states. In the future, our approach is thus expected to improve alongside advances in chemical shift predictors, force fields and generative models for conformational ensembles.

## Methods

### Enhanced-sampling all-atom molecular dynamics simulation

The free-energy surface of L99A T4-Lysozyme used here was derived using adaptive-width metadynamics simulations and was previously reported (***Wang et al., 2016***). We thus only briefly summarize the simulations here. First, the structure of the G state of L99A T4L (PDB ID code 3DMV) system was solvated in a dodecahedral box with the TIP3 water model and periodic boundary conditions with the distance between box and protein being 10 Å. Sodium and chloride ions were used to neutralize the system and simulations were run with the CHARMM22* force field. Production simulations were performed at 298K in the well-tempered ensemble.

Simulations were enhanced using metadynamics simulations with a set of path collective (CV) variables S_path_ and Z_path_. S_path_ represents the progress along a transition pathway that is based on the root-mean-square-deviation (RMSD) between the current structure and all reference structures along the pathway and can mathematically be described as:

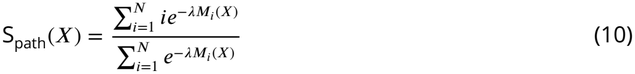

where X corresponds to the coordinates of the protein, *N* is the number of frames, *M*_*i*_(*X*) is the mean-square deviation of the atoms from the reference structure of the *i*’th frame, and *λ* is a smoothing parameter equal to the inverse of the average mean square displacement. Specifically, S_path_ was defined using an interpolation scheme between the structures of the G and E states of L99A T4L (PDB ID codes 3DMV and 2LCB, respectively; Fig. 2). Z_path_ measures how far S_path_ is away from the reference transition and is defined as:

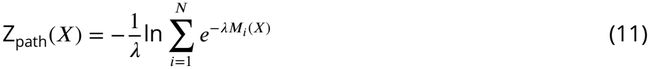

To perform the simulations GROMACS 4.6 and the PLUMED 2.1 plugin were used. For additional details the reader is referred to ***Wang et al. (2016***).

### Prediction of chemical shifts and chemical shift profiles

We predicted the chemical shifts using ShiftX2 (***Han et al., 2011***) for the ^13^C^*α*^ and ^13^C^′^ nuclei. ShiftX2 was used with default parameters and with the wrapper function from MDtraj. Chemical shift profiles were calculated for each residue from the all-atom MD trajectory (***Wang et al., 2016***). For each frame, chemical shifts were predicted and binned according to the corresponding value of S_path_. The predicted chemical shifts were then averaged within each bin, yielding a residue-specific average chemical shift as a function of the reaction coordinate S_path_.

### Calculation and fitting of the autocorrelation function and CPMG relaxation dispersion profiles

The autocorrelation function of the per-residue chemical shift trajectory was calculated using the Wiener–Khinchin theorem, which relates the autocorrelation function as the inverse Fourier transform of the signal’s power spectral density. The autocorrelation function was then fitted to a sum of *N*-exponential functions according to Eq. (6). Since each exponential integrates analytically *R*_ex_ follows in closed form from the fitted amplitudes and correlation times, rather than from a numerical integration, which is sensitive to noise and to truncation at long lag times. Specifically, each autocorrelation function was fitted using three exponential decay components with characteristic relaxation times 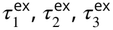 and the total amplitude *c*_4_ constrained to the value of the autocorrelation function at the initial time point, as follows:

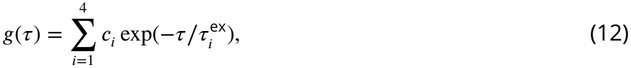

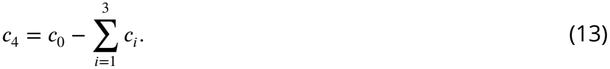

The fourth component was assigned a relaxation time of 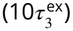 to account for a slowly decaying contribution at longer times without introducing an additional independent fitting parameter. Parameter estimation was performed using weighted nonlinear least-squares fitting.

To determine the CPMG relaxation dispersion profiles, the resulting fit parameters *c*_*i*_ and 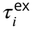 were used in Eq. (9) to calculate the corresponding relaxation dispersion profiles.

### *F*-test for conformational exchange

For each residue, we analyzed the CPMG relaxation dispersion data to assess the presence of significant conformational exchange. The experimental data 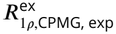 with associated errors σ were compared to two models: a null model assuming no chemical exchange and a model previously fitted to a two-state exchange model (***Bouvignies et al., 2011***) (hereafter referred to as the exchange model). The null model describes the intrinsic transverse relaxation rate in the absence of exchange, given by

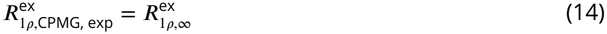

where a single parameter 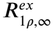 is fitted as a constant to the experimental data. The exchange model corresponds to the predicted relaxation rates obtained from a two-state exchange model fitted to the experimental CPMG dispersion data

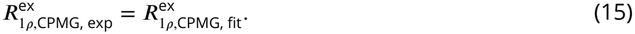

To compare these two models, the following residuals were evaluated

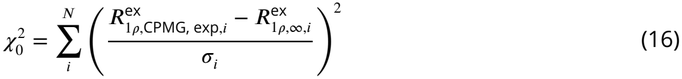

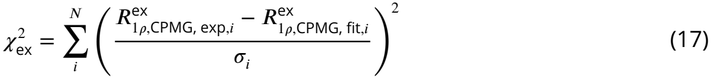

and compared using an *F*-test:

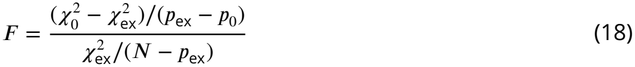

where *p*_0_ = 1, and *p*_ex_ = 3 is the number of fitted parameters to the null model and the exchange model and *N* corresponds to the number of data points. Statistical significance was assessed using the corresponding *F*-distribution

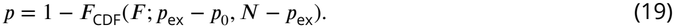

Residues with *p* < *β* were classified as exhibiting significant chemical exchange, while the rest was filtered out. To determine an appropriate significance threshold, *β* was systematically varied and the number of residues accepted was checked. Finally, we chose the *β* cutoff that gave the final number of residues exhibiting significant exchange reaching saturation (Fig. S1(A)). When the *F*-test was applied to multiple experimental datasets (e.g. ^13^C^*α*^ and ^13^C^′^), only residues that passed the test in all datasets were retained. Here, the selected cutoff threshold *β* = 10^−3^ was used for residues showing significant exchange in both ^13^C^*α*^ and ^13^C^′^ for further analysis (Fig. S1(B)). Note that the choice of which residues exhibit exchange can be made in many ways.

### Prediction of CPMG relaxation dispersion experiments

Comparison with experimental CPMG NMR relaxation dispersion rates 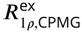 involved the calculation of two parameters *α* and *R*_2,intrinsic_, using

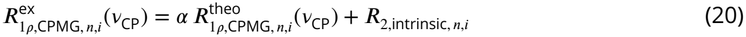

where 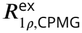 are the experimental relaxation rates and 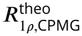 are obtained from the model approach for nucleus *n* (here ^13^C^*α*^ or ^13^C^′^), residue *i* and CPMG frequency *ν*_CP_. The theoretical rates were calculated separately for each nucleus, using the specific chemical shift autocorrelation function and Larmor frequency. The parameter *α* is fitted globally across all residues and both nuclei, while *R*_2,intrinsic_ is fitted per residue and per nucleus. Only residues that passed the *F*-test in both datasets were included. The fitted coefficients for the residues showing significant exchange (*β* = 10^−3^) were computed for all perturbations of the free-energy surface for *α* (Fig. S7(A)), ^13^C^*α*^ *R*_2,intrinsic_ (Fig. S7(B)) and ^13^C^′^ (Fig. S7(C)).

To compare the experimental and predicted relaxation profiles, the reduced total 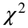 and residue-wise 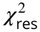 values were computed as:

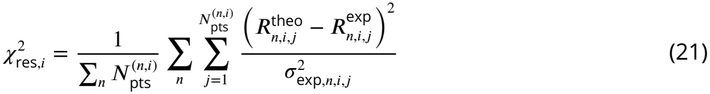

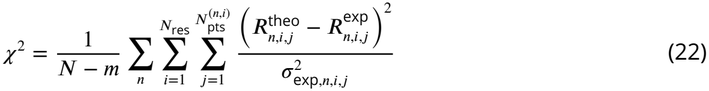

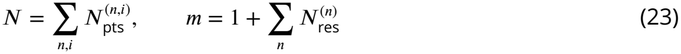

where *n* runs over the nuclei, *i* over the residues and *j* over the CPMG points. *N* is equal to the total number of data points and *m* the number of fitted parameters. *R*^theo^ are the predicted CPMG rates rescaled via Eq. (20) and *R*^exp^ the experimental ones with associated 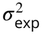 errors.

### Perturbation of the free-energy surface

The free-energy potential projected along the reaction coordinate RC = S_path_ was perturbed relative to the unperturbed baseline *F* with a linear slope,

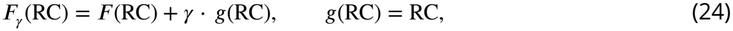

where the slope *γ* was varied from −1 to 1 in increments of 0.1. This perturbation changes the relative populations of the G and E states as well as the barrier between them.

## Data Availability

Scripts and data used for this work are available via GitHub (https://github.com/KULL-Centre/_2026_gusew_NMRex).

## Acknowledgements

We thank Lewis E. Kay for sharing the experimental L99A T4L relaxation dispersion data. We also thank Mikael Akke, Darian T. Yang and Julian O. Streit for helpful discussions and suggestions. We acknowledge support by the European Union (ERC, DynaPLIX, SyG-2022 101071843). Views and opinions expressed are however those of the authors only and do not necessarily reflect those of the European Union or the European Research Council. Neither the European Union nor the granting authority can be held responsible for them.

## Supplementary Material

### Supplementary Figures

**Figure S1.**
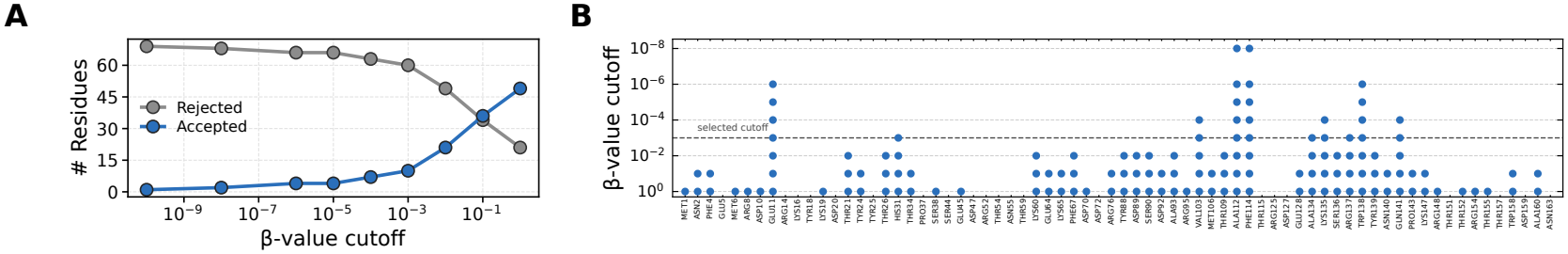
**(A)** The number of residues vs. the *β* cutoff that was systematically varied over the range from 1 until 10^−9^ is shown with the number of accepted (blue) and rejected (grey) residues using the F-test. **(B)** The changing cutoff from 1 until 10^−9^ is shown vs. the specific residues. The selected cutoff value of 10^−3^ is shown with a dashed line.

**Figure S2.**
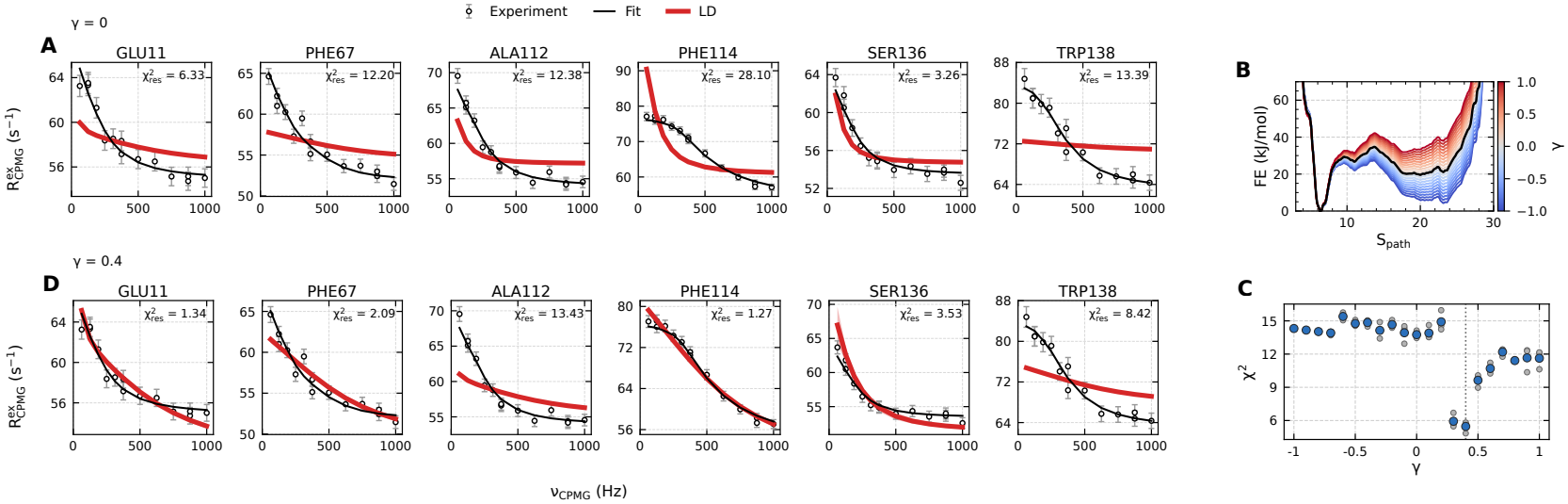
Predicted and rescaled ^13^C^*α*^ 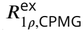 relaxation dispersion profiles, with rescaling to ^13^C^*α*^ data only. (A) Profiles for Glu11, Phe67, Ala112, Phe114, Ser136 and Trp138 from the Langevin dynamics (LD, red) for the unperturbed free-energy surface (*γ* = 0), overlaid with experimental data from (*Bouvignies et al*., *2011*) and the corresponding fitted two-state exchange model (black). The theoretical rates are rescaled to the ^13^C^*α*^ data alone. The 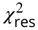 of each residue is given in the panel. (B) Perturbed free-energy surfaces with varying *γ* slopes, where *γ* ranges from −1 to 1 in increments of 0.1. The unperturbed surface (*γ* = 0) is shown in black. (C) Global *χ*^2^ as a function of the *γ* perturbation. The mean over three replicas is shown in blue and the individual replicas in gray. The dotted line marks *γ* = 0.4. (D) Same as (A) for *γ* = 0.4.

**Figure S3.**
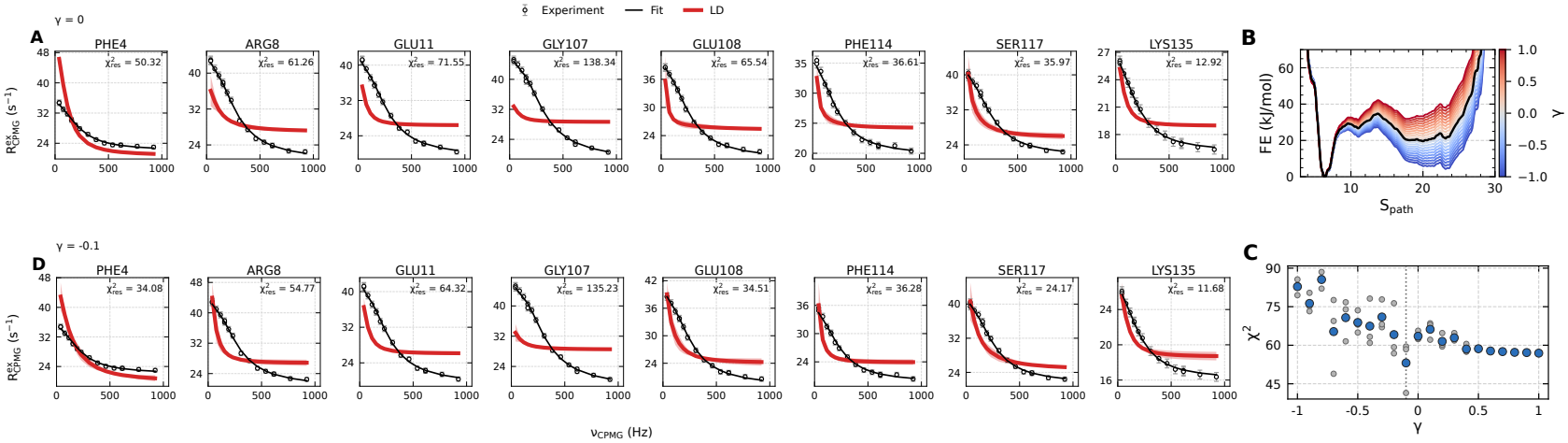
Predicted and rescaled ^13^C^′^ 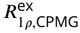 relaxation dispersion profiles, with rescaling to ^13^C^′^ data only. (A) Profiles for Phe4, Arg8,Glu11, Gly107, Glu108, Phe114, Ser117 and Lys135 from the Langevin dynamics (LD, red) for the unperturbed free-energy surface (*γ* = 0), overlaid with experimental data from (*Bouvignies et al*., *2011*) and the corresponding fitted two-state exchange model (black). The theoretical rates are rescaled to the ^13^C^′^ data alone. The 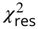 of each residue is given in the panel. (B) Perturbed free-energy surfaces with varying *γ* slopes, where *γ* ranges from −1 to 1 in increments of 0.1. The unperturbed surface (*γ* = 0) is shown in black. (C) Global *χ*^2^ as a function of the *γ* perturbation. The mean over three replicas is shown in blue and the individual replicas in gray. The dotted line marks *γ* = −0.1. (D) Same as (A) for *γ* = −0.1.

**Figure S4.**
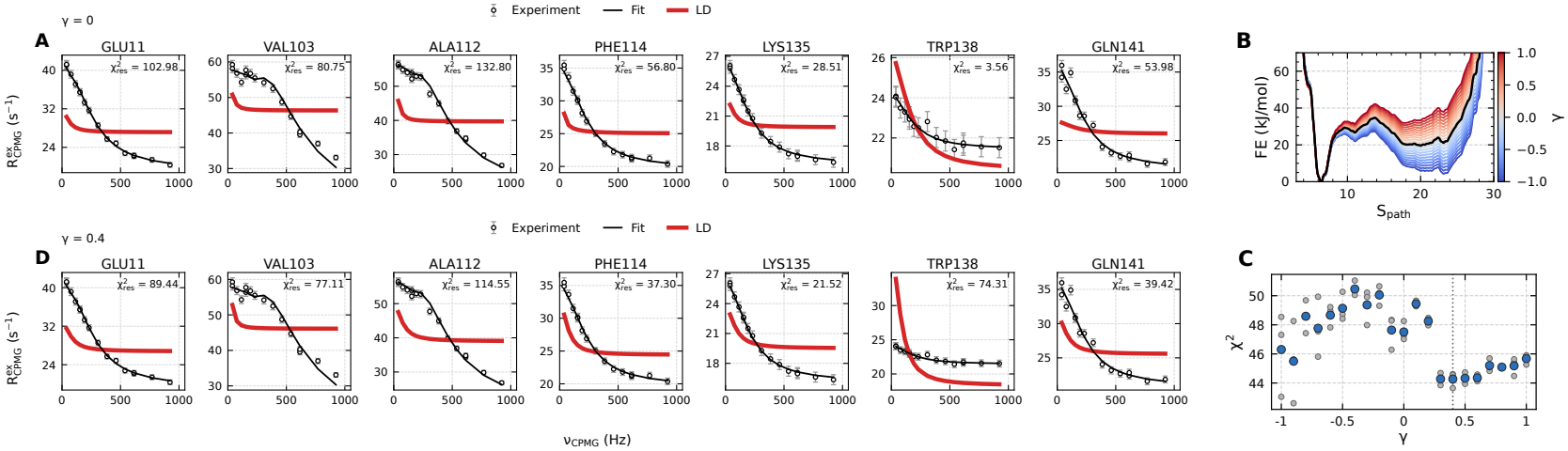
Predicted and rescaled ^13^C^′^ 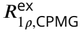 relaxation dispersion profiles, with joint rescaling to ^13^C^*α*^ and ^13^C^′^ data. (A) ^13^C^′^ profiles for Glu11, Val103, Ala112, Phe114, Lys135, Trp138 and Gln141 from the Langevin dynamics (LD, red) for the unperturbed free-energy surface (*γ* = 0), overlaid with experimental data from (*Bouvignies et al*., *2011*) and the corresponding fitted two-state exchange model (black). The theoretical rates are rescaled to the ^13^C^*α*^ and ^13^C^′^ data together. The 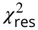 of each residue is given in the panel. (B) Perturbed free-energy surfaces with varying *γ* slopes, where *γ* ranges from −1 to 1 in increments of 0.1. The unperturbed surface (*γ* = 0) is shown in black. (C) Global *χ*^2^ as a function of the *γ* perturbation. The mean over three replicas is shown in blue and the individual replicas in gray. The dotted line marks *γ* = 0.4. (D) Same as (A) for *γ* = 0.4.

**Figure S5.**
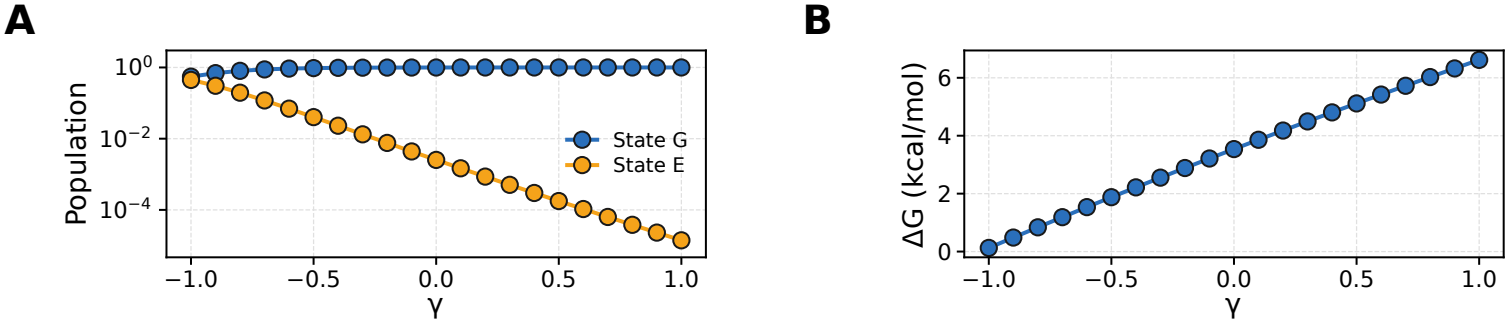
**(A)** Change of the population with varying *γ* slopes for the ground state (G state) and the ‘excited’ (E state). **(B)** Change of Δ*G* as a function of *γ*.

**Figure S6.**
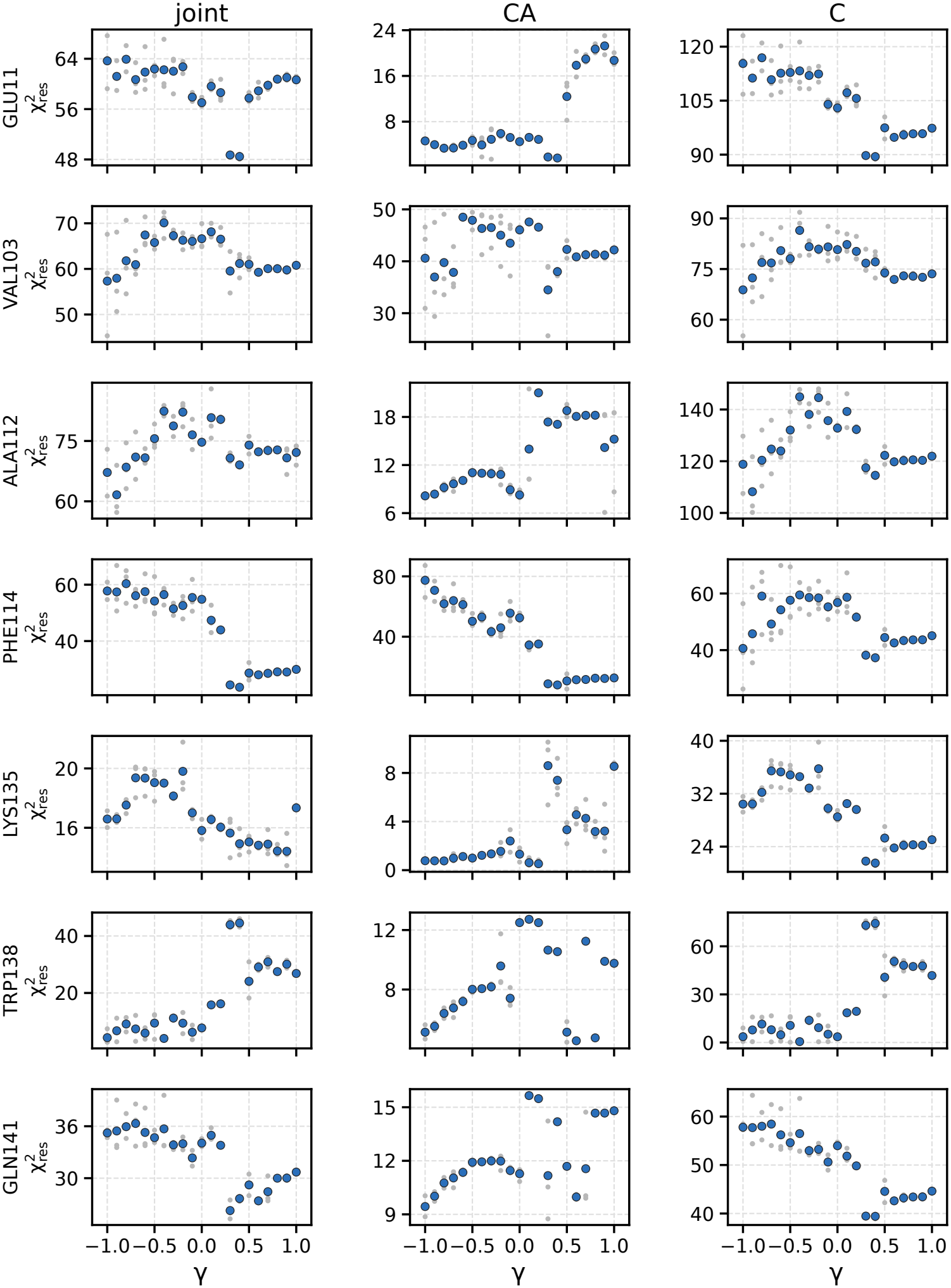
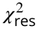 as a function of the tilt *γ* for the residues Glu11, Val103, Ala112, Phe114, Lys135, Trp138 and Gln141 (rows). Columns show the joint fit of ^13^C^*α*^ and ^13^C^′^ and the contributions of the ^13^C^*α*^ and ^13^C^′^ data to this joint fit. Blue: mean over three replicas and gray: individual replicas.

**Figure S7.**
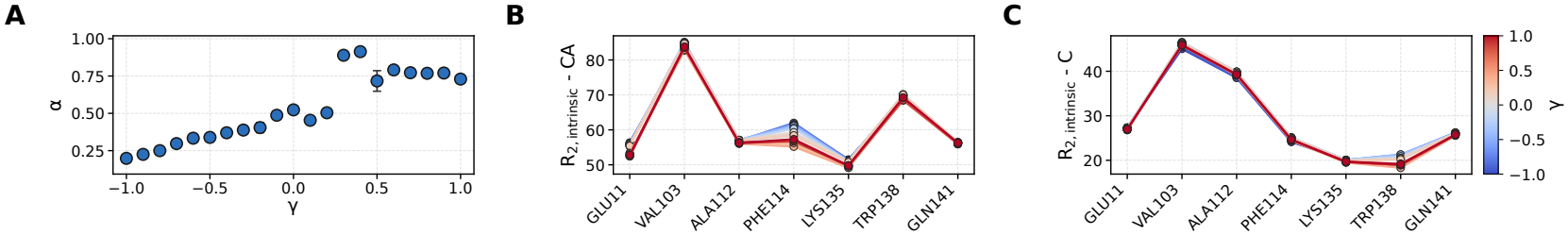
Estimation of the fitted parameters *α* (A), ^13^C^*α*^ *R*_2,intrinsic_ (B) and ^13^C^′^ *R*_2,intrinsic_ (C) vs. different *γ* values of the FES for scaling of the theoretical relaxation rates 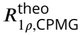 with experimental data 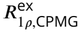.

**Figure S8.**
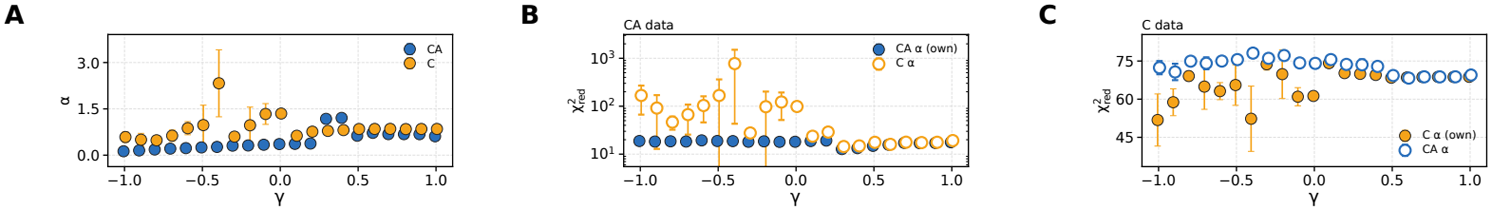
**(A)** Scaling factor *α* from fitting ^13^C^*α*^ (blue) and ^13^C^′^ (orange) separately as a function of the tilt *γ*. **(B)** Reduced *χ*^2^ for the ^13^C^*α*^ data with their own *α* (filled) and with the *α* obtained from ^13^C^′^ (open). **(C)** Same for the ^13^C^′^ data with their own *α* (filled) and the *α* from ^13^C^*α*^ (open).

**Figure S9.**
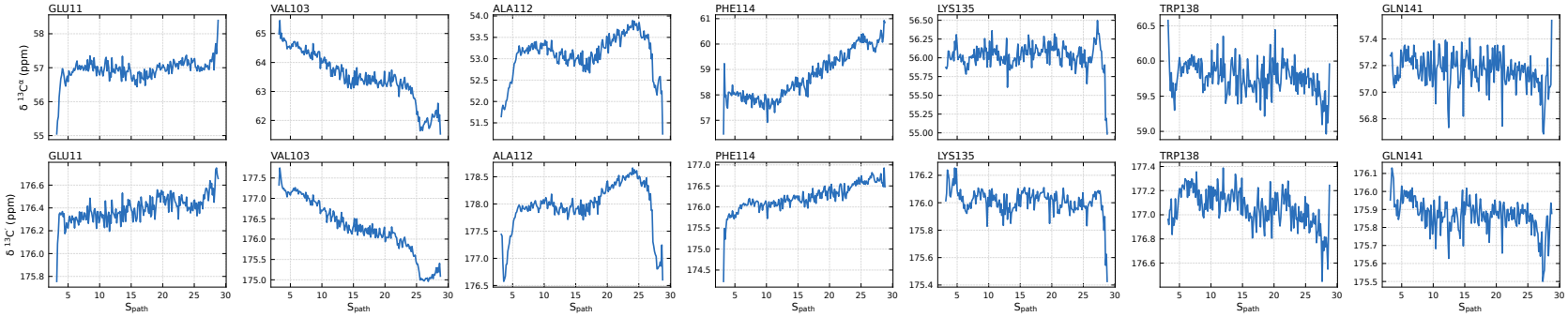
Mean chemical shifts of ^13^C^*α*^ (top row) and ^13^C^′^ (bottom row) as a function of the reaction coordinate S_path_ for the residues Glu11, Val103, Ala112, Phe114, Lys135, Trp138 and Gln141 obtained from the SHIFTX2 predictions of the MD frames averaged per S_path_ bin.

**Figure S10.**
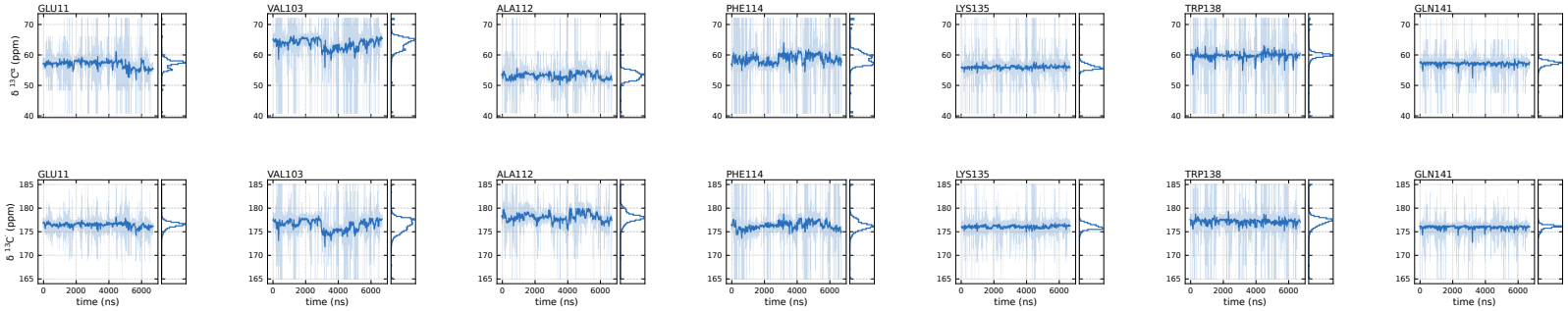
Chemical shifts predicted from the MD simulation with SHIFTX2 for ^13^C^*α*^ (top row) and ^13^C^′^ (bottom row) of Glu11, Val103, Ala112, Phe114, Lys135, Trp138 and Gln141. Each panel shows the shift of every frame as a function of simulation time (light line), with the running mean over 200 frames (dark line). The right panel shows the distribution of the per-frame shifts.

## References

Abragam A. The Principles of Nuclear Magnetism. Oxford: Clarendon Press; 1961.

Aliev AE, Kulke M, Khaneja HS, Chudasama V, Sheppard TD, Lanigan RM. Motional timescale predictions by molecular dynamics simulations: Case study using proline and hydroxyproline sidechain dynamics. Proteins: Structure, Function, and Bioinformatics. 2014; 82(2):195–215. https://doi.org/10.1002/prot.24350, doi: 10.1002/prot.24350.

Allison JR. Using simulation to interpret experimental data in terms of protein conformational ensembles. Current Opinion in Structural Biology. 2017 Apr; 43:79–87. https://www.sciencedirect.com/science/article/pii/S0959440X16302056, doi: 10.1016/j.sbi.2016.11.018.

Baase WA, Liu L, Tronrud DE, Matthews BW. Lessons from the lysozyme of phage T4. Protein Science. 2010 Apr; 19(4):631–641. https://doi.org/10.1002/pro.344, doi: 10.1002/pro.344.

Barducci A, Bussi G, Parrinello M. Well-Tempered Metadynamics: A Smoothly Converging and Tunable Free-Energy Method. Physical Review Letters. 2008; 100(2):020603. https://doi.org/10.1103/PhysRevLett.100.020603, doi: 10.1103/PhysRevLett.100.020603.

Bonomi M, Heller GT, Camilloni C, Vendruscolo M. Principles of protein structural ensemble determination. Current Opinion in Structural Biology. 2017 Feb; 42:106–116. https://www.sciencedirect.com/science/article/pii/S0959440X16302330, doi: 10.1016/j.sbi.2016.12.004.

Bottaro S, Bengtsen T, Lindorff-Larsen K. In: Integrating Molecular Simulation and Experimental Data: A Bayesian/Maximum Entropy Reweighting Approach New York, NY: Springer US; 2020. p. 219–240. doi: 10.1007/978-1-0716-0270-6_15.

Bouvignies G, Vallurupalli P, Hansen DF, Correia BE, Lange O, Bah A, Vernon RM, Dahlquist FW, Baker D, Kay LE. Solution structure of a minor and transiently formed state of a T4 lysozyme mutant. Nature. 2011 Sep; 477(7362):111–114. https://doi.org/10.1038/nature10349, doi: 10.1038/nature10349.

Brotzakis ZF, Rekatsinas N. Anneal-MaxCal: kinetic ensembles from a Markov model learned along a solute-tempering ladder. bioRxiv. 2026 Jan; p. 2026.10.05.756723. http://biorxiv.org/content/early/2026/10/09/2026.10.05.756723.abstract.

Brotzakis ZF, Vendruscolo M, Bolhuis PG. A method of incorporating rate constants as kinetic constraints in molecular dynamics simulations. Proceedings of the National Academy of Sciences. 2021 Jan; 118(2):e2012423118. https://doi.org/10.1073/pnas.2012423118, doi: 10.1073/pnas.2012423118.

Bussi G, Laio A. Using metadynamics to explore complex free-energy landscapes. Nature Reviews Physics. 2020 Apr; 2(4):200–212. https://doi.org/10.1038/s42254-020-0153-0, doi: 10.1038/s42254-020-0153-0.

Case DA. Chemical shifts in biomolecules. Current Opinion in Structural Biology. 2013 Apr; 23(2):172–176. https://www.sciencedirect.com/science/article/pii/S0959440X13000237, doi: 10.1016/j.sbi.2013.01.007.

Chatfield DC, Szabo A, Brooks BR. Molecular Dynamics of Staphylococcal Nuclease: Comparison of Simulation with 15N and 13C NMR Relaxation Data. Journal of the American Chemical Society. 1998 Jun; 120(21):5301–5311. https://doi.org/10.1021/ja972215n, doi: 10.1021/ja972215n.

Chiliveri SC, Deshmukh MV. Recent excitements in protein NMR: Large proteins and biologically relevant dynamics. Journal of Biosciences. 2016 Dec; 41(4):787–803. https://doi.org/10.1007/s12038-016-9640-y, doi: 10.1007/s12038-016-9640-y.

Daffern N, Nordyke C, Zhang M, Palmer AG, Straub JE. Dynamical Models of Chemical Exchange in Nuclear Magnetic Resonance Spectroscopy. The Biophysicist. 2022; 3(1):13–34. https://thebiophysicist.kglmeridian.com/view/journals/biop/3/1/article-p13.xml, doi: 10.35459/tbp.2021.000201.

Darrows MY, Kodituwakku D, Xue J, Pickering I, Terrel NS, Roitberg AE. LEGOLAS: A Machine Learning Method for Rapid and Accurate Predictions of Protein NMR Chemical Shifts. Journal of Chemical Theory and Computation. 2025 Apr; 21(8):4266–4275. https://doi.org/10.1021/acs.jctc.5c00026, doi: 10.1021/acs.jctc.5c00026.

Deverell C, Morgan RE, Strange JH. Studies of chemical exchange by nuclear magnetic relaxation in the rotating frame. Molecular Physics. 1970 Apr; 18(4):553–559. https://doi.org/10.1080/00268977000100611, doi: 10.1080/00268977000100611.

Fass J, Sivak DA, Crooks GE, Beauchamp KA, Leimkuhler B, Chodera JD. Quantifying Configuration-Sampling Error in Langevin Simulations of Complex Molecular Systems. Entropy. 2018; 20(5):318. https://doi.org/10.3390/e20050318, doi: 10.3390/e20050318.

Gusew D, Henning Hansen CG, Lindorff-Larsen K. Integrative modelling of biomolecular dynamics. Current Opinion in Structural Biology. 2026 Feb; 96:103195. https://www.sciencedirect.com/science/article/pii/S0959440X25002131, doi: 10.1016/j.sbi.2025.103195.

Han B, Liu Y, Ginzinger SW, Wishart DS. SHIFTX2: significantly improved protein chemical shift prediction. Journal of Biomolecular NMR. 2011 May; 50(1):43–57. https://doi.org/10.1007/s10858-011-9478-4, doi: 10.1007/s10858-011-9478-4.

Hansen DF, Vallurupalli P, Kay LE. Using relaxation dispersion NMR spectroscopy to determine structures of excited, invisible protein states. Journal of Biomolecular NMR. 2008 Jul; 41(3):113–120. https://doi.org/10.1007/s10858-008-9251-5, doi: 10.1007/s10858-008-9251-5.

Henning Hansen CG, Orioli S, Lindorff-Larsen K. A Bayesian Approach to Interpret Time-Resolved Experiments Using Molecular Simulations. ACS Physical Chemistry Au. 2026 Jul; 6(4):878–886. https://doi.org/10.1021/acsphyschemau.6c00050, doi: 10.1021/acsphyschemau.6c00050.

Hoffmann F, Mulder FAA, Schäfer LV. Predicting NMR relaxation of proteins from molecular dynamics simulations with accurate methyl rotation barriers. The Journal of Chemical Physics. 2020 Feb; 152(8):084102. https://doi.org/10.1063/1.5135379, doi: 10.1063/1.5135379.

Hummer G. Position-dependent diffusion coefficients and free energies from Bayesian analysis of equilibrium and replica molecular dynamics simulations. New Journal of Physics. 2005 Jan; 7(1):34. https://doi.org/10.1088/1367-2630/7/1/034, doi: 10.1088/1367-2630/7/1/034.

Hummer G, Köfinger J. Bayesian ensemble refinement by replica simulations and reweighting. The Journal of Chemical Physics. 2015 Dec; 143(24):243150. https://doi.org/10.1063/1.4937786, doi: 10.1063/1.4937786.

Igumenova TI, Frederick KK, Wand AJ. Characterization of the Fast Dynamics of Protein Amino Acid Side Chains Using NMR Relaxation in Solution. Chemical Reviews. 2006 Apr; 106(5):1672–1699. https://doi.org/10.1021/cr040422h, doi: 10.1021/cr040422h.

Jarymowycz VA, Stone MJ. Fast Time Scale Dynamics of Protein Backbones: NMR Relaxation Methods, Applications, and Functional Consequences. Chemical Reviews. 2006 Apr; 106(5):1624–1671. https://doi.org/10.1021/cr040421p, doi: 10.1021/cr040421p.

Kessler H, Griesinger C, Lautz J, Mueller A, Van Gunsteren WF, Berendsen HJC. Conformational dynamics detected by nuclear magnetic resonance NOE values and J coupling constants. Journal of the American Chemical Society. 1988 May; 110(11):3393–3396. https://doi.org/10.1021/ja00219a008, doi: 10.1021/ja00219a008.

Kieninger S, Keller BG. GROMACS Stochastic Dynamics and BAOAB Are Equivalent Configurational Sampling Algorithms. Journal of Chemical Theory and Computation. 2022 Oct; 18(10):5792–5798. https://doi.org/10.1021/acs.jctc.2c00585, doi: 10.1021/acs.jctc.2c00585.

Kolloff C, Olsson S. Rescuing off-equilibrium simulation data through dynamic experimental data with dynAMMo. Machine Learning: Science and Technology. 2023 Dec; 4(4):045050. https://doi.org/10.1088/2632-2153/ad10ce, doi: 10.1088/2632-2153/ad10ce.

Koss H, Rance M, Palmer AG. General expressions for R1ρ relaxation for N-site chemical exchange and the special case of linear chains. Journal of Magnetic Resonance. 2017 Jan; 274:36–45. https://www.sciencedirect.com/science/article/pii/S1090780716302245, doi: 10.1016/j.jmr.2016.10.015.

Krivov SV, Karplus M. Diffusive reaction dynamics on invariant free energy profiles. Proceedings of the National Academy of Sciences. 2008 Sep; 105(37):13841–13846. https://doi.org/10.1073/pnas.0800228105, doi: 10.1073/pnas.0800228105.

Kümmerer F, Orioli S, Harding-Larsen D, Hoffmann F, Gavrilov Y, Teilum K, Lindorff-Larsen K. Fitting Side-Chain NMR Relaxation Data Using Molecular Simulations. Journal of Chemical Theory and Computation. 2021 Aug; 17(8):5262–5275. https://doi.org/10.1021/acs.jctc.0c01338, doi: 10.1021/acs.jctc.0c01338.

Kümmerer F, Orioli S, Lindorff-Larsen K. Fitting Force Field Parameters to NMR Relaxation Data. Journal of Chemical Theory and Computation. 2023 Jun; 19(12):3741–3751. https://doi.org/10.1021/acs.jctc.3c00174, doi: 10.1021/acs.jctc.3c00174.

Leimkuhler B, Matthews C. Rational Construction of Stochastic Numerical Methods for Molecular Sampling. Applied Mathematics Research eXpress. 2013 Jan; 2013(1):34–56. https://doi.org/10.1093/amrx/abs010, doi: 10.1093/amrx/abs010.

Levy RM, Karplus M, Wolynes PG. NMR relaxation parameters in molecules with internal motion: exact Langevin trajectory results compared with simplified relaxation models. Journal of the American Chemical Society. 1981 Oct; 103(20):5998–6011. https://doi.org/10.1021/ja00410a002, doi: 10.1021/ja00410a002.

Lewis S, Hempel T, Jiménez-Luna J, Gastegger M, Xie Y, Foong AYK, Satorras VG, Abdin O, Veeling BS, Zaporozhets I, Chen Y, Yang S, Foster AE, Schneuing A, Nigam J, Barbero F, Stimper V, Campbell A, Yim J, Lienen M, et al. Scalable emulation of protein equilibrium ensembles with generative deep learning. Science. 2025; 389(6761):eadv9817. https://doi.org/10.1126/science.adv9817, doi: 10.1126/science.adv9817.

Li DW, Brüschweiler R. PPM: a side-chain and backbone chemical shift predictor for the assessment of protein conformational ensembles. Journal of Biomolecular NMR. 2012 Nov; 54(3):257–265. https://doi.org/10.1007/s10858-012-9668-8, doi: 10.1007/s10858-012-9668-8.

Lindorff-Larsen K, Maragakis P, Piana S, Shaw DE. Picosecond to Millisecond Structural Dynamics in Human Ubiquitin. The Journal of Physical Chemistry B. 2016 Aug; 120(33):8313–8320. https://doi.org/10.1021/acs.jpcb.6b02024, doi: 10.1021/acs.jpcb.6b02024.

Loria JP, Rance M, Palmer AG. A TROSY CPMG sequence for characterizing chemical exchange in large proteins. Journal of Biomolecular NMR. 1999 Oct; 15(2):151–155. https://doi.org/10.1023/A:1008355631073, doi: 10.1023/A:1008355631073.

Malm CK, Girych M, Rindfleisch T, Hoeflich J, Kav B, Ollila OHS. NMR spin relaxation enables the selection of realistic intrinsically disordered protein ensembles from molecular dynamics simulations. Communications Chemistry. 2026 Aug; 9(1):385. https://doi.org/10.1038/s42004-026-02155-8, doi: 10.1038/s42004-026-02155-8.

Maragakis P, Lindorff-Larsen K, Eastwood MP, Dror RO, Klepeis JL, Arkin IT, Jensen MØ, Xu H, Trbovic N, Friesner RA, Palmer AG, Shaw DE. Microsecond Molecular Dynamics Simulation Shows Effect of Slow Loop Dynamics on Backbone Amide Order Parameters of Proteins. The Journal of Physical Chemistry B. 2008 May; 112(19):6155–6158. https://doi.org/10.1021/jp077018h, doi: 10.1021/jp077018h.

Mittermaier A, Kay LE. New Tools Provide New Insights in NMR Studies of Protein Dynamics. Science. 2006 Apr; 312(5771):224–228. https://doi.org/10.1126/science.1124964, doi: 10.1126/science.1124964.

Olsson S, Noé F. Mechanistic Models of Chemical Exchange Induced Relaxation in Protein NMR. Journal of the American Chemical Society. 2017 Jan; 139(1):200–210. https://doi.org/10.1021/jacs.6b09460, doi: 10.1021/jacs.6b09460.

Olsson S, Wu H, Paul F, Clementi C, Noé F. Combining experimental and simulation data of molecular processes via augmented Markov models. Proceedings of the National Academy of Sciences. 2017 Aug; 114(31):8265–8270. https://doi.org/10.1073/pnas.1704803114, doi: 10.1073/pnas.1704803114.

Orioli S, Larsen AH, Bottaro S, Lindorff-Larsen K. In: Chapter Three - How to learn from inconsistencies: Integrating molecular simulations with experimental data, vol. 170 of Computational Approaches for Understanding Dynamical Systems: Protein Folding and Assembly Academic Press; 2020. p. 123–176. https://www.sciencedirect.com/science/article/pii/S1877117319302121, doi: 10.1016/bs.pmbts.2019.12.006.

Palmer AG, Case DA. Molecular dynamics analysis of NMR relaxation in a zinc-finger peptide. Journal of the American Chemical Society. 1992; 114(23):9059–9067. https://doi.org/10.1021/ja00049a043, doi: 10.1021/ja00049a043.

Palmer AG, Koss H. In: Chapter Six - Chemical Exchange, vol. 615 of Biological NMR Part B Academic Press; 2019. p. 177–236. https://www.sciencedirect.com/science/article/pii/S0076687918303914, doi: 10.1016/bs.mie.2018.09.028.

Palmer AG, Massi F. Characterization of the Dynamics of Biomacromolecules Using Rotating-Frame Spin Relaxation NMR Spectroscopy. Chemical Reviews. 2006 May; 106(5):1700–1719. https://doi.org/10.1021/cr0404287, doi: 10.1021/cr0404287.

Peter C, Daura X, van Gunsteren WF. Calculation of NMR-relaxation parameters for flexible molecules from molecular dynamics simulations. Journal of Biomolecular NMR. 2001 Aug; 20(4):297–310. https://doi.org/10.1023/A:1011241030461, doi: 10.1023/A:1011241030461.

Prompers JJ, Brüschweiler R. General Framework for Studying the Dynamics of Folded and Nonfolded Proteins by NMR Relaxation Spectroscopy and MD Simulation. Journal of the American Chemical Society. 2002 Apr; 124(16):4522–4534. https://doi.org/10.1021/ja012750u, doi: 10.1021/ja012750u.

Salvi N, Abyzov A, Blackledge M. Multi-Timescale Dynamics in Intrinsically Disordered Proteins from NMR Relaxation and Molecular Simulation. The Journal of Physical Chemistry Letters. 2016 Jul; 7(13):2483–2489. https://doi.org/10.1021/acs.jpclett.6b00885, doi: 10.1021/acs.jpclett.6b00885.

Salvi N, Abyzov A, Blackledge M. Solvent-dependent segmental dynamics in intrinsically disordered proteins. Science Advances. 2019; 5(6):eaax2348. https://doi.org/10.1126/sciadv.aax2348, doi: 10.1126/sciadv.aax2348.

Sanabria H, Rodnin D, Hemmen K, Peulen TO, Felekyan S, Fleissner MR, Dimura M, Koberling F, Kühnemuth R, Hubbell W, Gohlke H, Seidel CAM. Resolving dynamics and function of transient states in single enzyme molecules. Nature Communications. 2020 Mar; 11(1):1231. https://doi.org/10.1038/s41467-020-14886-w, doi: 10.1038/s41467-020-14886-w.

Sapienza PJ, Lee AL. Using NMR to study fast dynamics in proteins: methods and applications. Current Opinion in Pharmacology. 2010 Dec; 10(6):723–730. https://www.sciencedirect.com/science/article/pii/S147148921000144X, doi: 10.1016/j.coph.2010.09.006.

Sauerwein AC, Hansen DF. In: Berliner L, editor. Relaxation Dispersion NMR Spectroscopy Boston, MA: Springer US; 2015. p. 75–132. https://doi.org/10.1007/978-1-4899-7621-5_3, doi: 10.1007/978-1-4899-7621-5_3.

Shen Y, Bax A. SPARTA+: a modest improvement in empirical NMR chemical shift prediction by means of an artificial neural network. Journal of Biomolecular NMR. 2010 Sep; 48(1):13–22. https://doi.org/10.1007/s10858-010-9433-9, doi: 10.1007/s10858-010-9433-9.

Tiwari VP, Khandave NP, Hansen DF, Bouvignies G, Kay LE, Vallurupalli P. Using CEST NMR to discover previously unobserved states on the free energy surface of proteins: Application to the L99A cavity mutant of T4 lysozyme. Journal of Biological Chemistry. 2026 Jan; 302(1):110989. https://www.sciencedirect.com/science/article/pii/S0021925825028418, doi: 10.1016/j.jbc.2025.110989.

Tollinger M, Skrynnikov NR, Mulder FAA, Forman-Kay JD, Kay LE. Slow Dynamics in Folded and Unfolded States of an SH3 Domain. Journal of the American Chemical Society. 2001 Oct; 123(46):11341–11352. https://doi.org/10.1021/ja011300z, doi: 10.1021/ja011300z.

Trott O, Palmer AG. Theoretical study of R1ρ rotating-frame and R2 free-precession relaxation in the presence of n-site chemical exchange. Journal of Magnetic Resonance. 2004; 170(1):104–112. https://www.sciencedirect.com/science/article/pii/S1090780704001752, doi: 10.1016/j.jmr.2004.06.005.

Vallurupalli P, Bouvignies G, Kay LE. Increasing the Exchange Time-Scale That Can Be Probed by CPMG Relaxation Dispersion NMR. The Journal of Physical Chemistry B. 2011 Nov; 115(49):14891–14900. https://doi.org/10.1021/jp209610v, doi: 10.1021/jp209610v.

Vallurupalli P, Chakrabarti N, Pomès R, Kay LE. Atomistic picture of conformational exchange in a T4 lysozyme cavity mutant: an experiment-guided molecular dynamics study. Chemical Science. 2016 Jun; 7(6):3602–3613. https://doi.org/10.1039/c5sc03886c, doi: 10.1039/c5sc03886c.

Vallurupalli P, Tiwari VP, Ghosh S. A Double-Resonance CEST Experiment To Study Multistate Protein Conformational Exchange: An Application to Protein Folding. The Journal of Physical Chemistry Letters. 2019 May; 10(11):3051–3056. https://doi.org/10.1021/acs.jpclett.9b00985, doi: 10.1021/acs.jpclett.9b00985.

Wang Y, Papaleo E, Lindorff-Larsen K. Mapping transiently formed and sparsely populated conformations on a complex energy landscape. eLife. 2016 Aug; 5:e17505. https://doi.org/10.7554/eLife.17505, doi: 10.7554/eLife.17505.

Xue M, Wakamoto T, Kejlberg C, Yoshimura Y, Nielsen TA, Risør MW, Sanggaard KW, Kitahara R, Mulder FAA. How internal cavities destabilize a protein. Proceedings of the National Academy of Sciences. 2019 Oct; 116(42):21031–21036. https://doi.org/10.1073/pnas.1911181116, doi: 10.1073/pnas.1911181116.

Xue Y, Ward JM, Yuwen T, Podkorytov IS, Skrynnikov NR. Microsecond Time-Scale Conformational Exchange in Proteins: Using Long Molecular Dynamics Trajectory To Simulate NMR Relaxation Dispersion Data. Journal of the American Chemical Society. 2012 Feb; 134(5):2555–2562. https://doi.org/10.1021/ja206442c, doi: 10.1021/ja206442c.

